# A novel chitosan hydrogel as Bacteriophage Carriers: Optimization, Characterization, and Antibiofilm Efficacy

**DOI:** 10.64898/2026.12.03.771250

**Authors:** Zahra Aliakbar Ahovan, Emma Barry, Alkis J. Psaltis, Peter-John Wormald, Sarah Vreugde, Muhammed Awad

## Abstract

Bacterial biofilms contribute to chronic infections, including infected wounds where high antibiotic tolerance can cause treatment failure, infection relapse, and delayed healing. Bacteriophage therapy offers a promising alternative for biofilm associated infections, especially those involving antimicrobial resistant (AMR) strains. Herein, a chemically crosslinked chitosan-succinate-genipin (CS/GP) hydrogel is evaluated as a localized delivery system for Staphylococcus. aureus phages. Different concentrations of CS and genipin are used to fabricate a hydrogel with high biocompatibility for both phages and host cells. A genipin concentration of 0.03 (w/v %) provides optimal formulation, exhibiting 60 % swelling after 24 h and 90% degradation after 168 h and successfully entrapping phages (2.6 × 10^8 PFU/gram hydrogel) with sustained release over 72 h. Furthermore, human epithelial cells tolerate the hydrogel after 72 h of incubation time with >70% cell viability. The hydrogel loaded with phage cocktail reduces S. aureus biofilm viability by 4-log and biofilm biomass by 70 % (p < 0.0001), showing significant antibiofilm efficiency compared to both unformulated phage and untreated controls (p < 0.0001). These findings highlight that the genipin-CS hydrogel is a promising localised delivery system for phages with enhanced antibiofilm efficacy, emphasising its potential as a wound dressing for infected chronic wounds.

## 1. Introduction

Chronic wound infections pose a critical challenge to the global healthcare system due to the increasing number of antimicrobial resistant (AMR) pathogens that worsen the condition [1]. The condition affects 6.5 million people in the USA and millions of individuals worldwide [2] with an estimated global cost of over $140 billion annually [3]. These types of wounds provide a suitable environment for various pathogens like *Staphylococcus aureus, Pseudomonas aeruginosa,* and *Acinetobacter baumannii* [4]. In addition to the high prevalence of inherent AMR, these bacteria grow as aggregated colonies known as biofilms [5]. Biofilms serve as a protective barrier against mechanical and chemical assaults, which make bacteria residing within biofilms more tolerant to antibiotics compared to the planktonic mode of growth. This tolerance to antimicrobial agents is ascribed to the dense structure of extracellular polymeric substances (EPS) that form the biofilm matrix which restricts the diffusion of antibiotics and phages [6, 7].

Topical antibiotics are commonly used to treat infected wounds; however, they have limited efficacy against biofilms and require more advanced delivery systems to promote their antibacterial activity [8]. Although alternative antibacterial agents like antimicrobial peptides (AMPs) [9] and nanoparticles (NPs) [10] have shown promise to target biofilm associated infections, limitation in stability, toxicity, and lack of specificity reduced their benefits [9, 10].

Phage therapy is a promising approach to combat bacterial infections and was introduced before the discovery of antibiotics [11]. Phages are viruses that can selectively target and kill pathogenic bacteria, often with high specificity, without disturbing non-targeted commensal species [12]. Moreover, recent studies have confirmed the efficacy of phage to treat biofilm-mediated infections and their adaptability in both acute and chronic wound models [5, 13, 14]. However, phage therapy faces several limitations like narrow host range [15], and lack of suitable delivery systems [16] [17]. To address the narrow host range, it is common to use phage cocktails or combine phage with other antibacterial agents [18] [17]. Current delivery methods such as applying phages in liquid buffers or on wound dressings are not efficient due to the short contact time between the phage and target bacteria [16, 17]. To overcome this problem, loading phages into biocompatible biomaterials could boost phage localisation, stability and sustained release [19].

Hydrogels are 3D cross-linked structures with low toxicity and good biocompatibility, and they have recently gained attention as a promising phage delivery system [20]. Different types of polymers like chitosan [21], alginate [22], polyethylene oxide (PEO) [23], and polyethylene glycol (PEG) [24] are used to develop hydrogels. Chitosan is a cationic polysaccharide that is obtained by the deacetylation process of chitin and can be used in different forms including films, sponges, and microspheres [21]. Although chitosan is known for its good biocompatibility, biodegradability, and non-toxic properties as natural biopolymer, it has low mechanical strength and solubility at physiological pH [25]. Chitosan can be formulated into hydrogel using either physical or chemical crosslinking [26]. However, physically cross-linked hydrogels are less stable compared to chemically cross-linked counterparts [27]. Therefore, chemical cross-linking is preferable to enhance the mechanical strength and stability of hydrogels through the formation of covalent bonds that maintain permanent network structures [28, 29].

Different chemical cross-linkers can be used for hydrogel formation including glutaraldehyde that has been widely used for fabricating chitosan-based hydrogels. However, it has significant cytotoxicity and irritates the skin, which limits its utility in medical applications [30]. In contrast, genipin (GP) is a natural cross-linker obtained from Gardenia jasminoides fruit and is 1000 times less toxic than glutaraldehyde [31]. However, the reaction conditions between chitosan and crosslinkers, e.g. acidic pH to solubilise chitosan, are not suitable for phage loading as most phages are inactivated in such environment [14, 32]. Therefore, in this study we employed a water-soluble form of chitosan known as chitosan succinate. Chitosan-succinate (CS) is a modified form of chitosan produced by reacting chitosan with succinic acid through an acylation reaction to bind succinyl groups to part of the amine groups of chitosan polymers [33]. This modification enhances its water solubility and mechanical strength at physiological pH and boosts its clinical application for the delivery of sensitive biologics. To ensure the biocompatibility of the hydrogel, we crosslinked CS with genipin at neutral pH and evaluated its potential to form a stable hydrogel as a delivery system for phages against *Staphylococcus aureus* chronic infections model *in vitro*.

**Figure 1** provides a schematic overview of the experimental workflow and key findings of the study.

**Figure 1.**
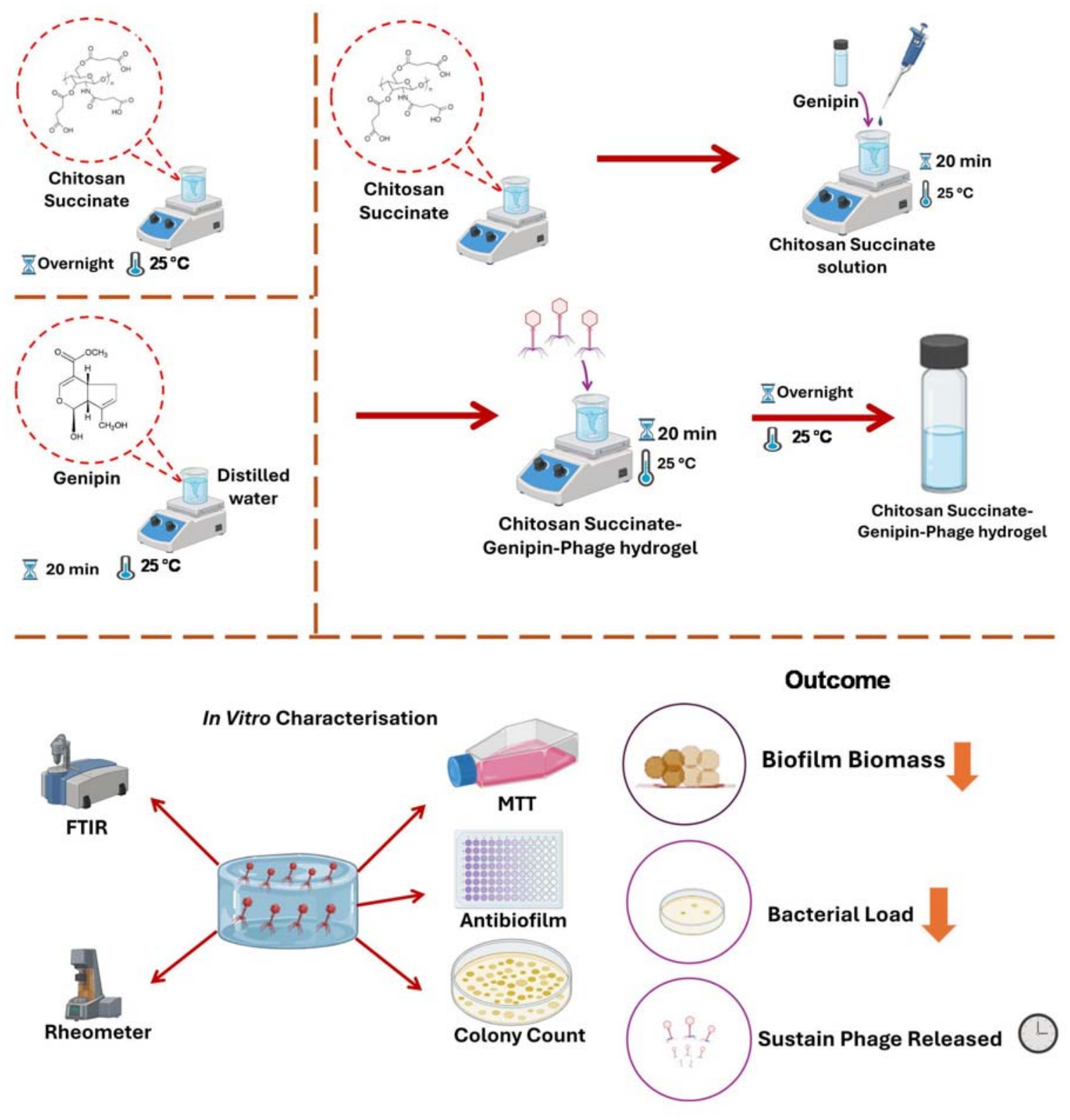
Schematic representation of the process of fabrication of phage loaded gel. **Step 1.** Chitosan succinate dissolved into water and genipin diluted into water, separately. **Step 2.** Different concentration of genipin added dropwise to the chitosan solution. **Step 3.** Phage cocktail added to solution to produce chitosan succinate-genipin hydrogel loaded with phage cocktail. **Step 4.** Physiochemical properties and antibacterial activities were determined *in vitro*.

## 2. Materials and Methods

### 2.1. Materials and study design

Chitosan succinate, 85% deacetylated was obtained from Chitogel^TM^ (CAS NO 78809-92-4, Chitogel Ptd Ltd, Wellington, New Zealand); Genipin MW 100,000 (CSA Scientific Co., Ltd, CAS No 690277-8, Corsham, United Kingdom); Dulbecco’s Modified Eagle’s Medium (DMEM, high glucose, HEPES, 12,430,054, Thermo Fisher, Australia), Fetal Bovine Serum (10% FBS, qualified, heat inactivated, Thermo Fisher), Phosphate-buffered saline (PBS), Tryptic Soy Broth (TSB) media, Agar and MTT (3-(4,5-dimethylthiazol-2-yl)-2,5-diphenyltetrazolium bromide) were purchased from Sigma-Aldrich (St. Louis, MO, USA).

### 2.2. Ethics, bacterial strains, and growth conditions

Ethics approval for the collection and use of clinical isolates (CIs) was obtained from the Central Adelaide Local Health Network Human Research Ethics Committee (CALHN HREC), Adelaide, South Australia (Ref 13604), and the Calvary St Vincent’s HREC (Ref: 19-CHREC-E003). All participants provided signed informed consent prior to collection of samples. The *S. aureus*-C284 clinical isolate used in this study was retrieved from glycerol stocks and cultured at 37 ^°^C overnight on nutrient agar (NA, Oxoid Ltd, Hampshire, UK). *S. aureus* RN4220 was from the American Type Culture Collection (ATCC, Manassas, USA). An isolated colony was propagated in 15.0 mL tryptic soy broth (TSB, 1X, Oxoid Ltd, Hampshire, UK) overnight in a shaking incubator (180 rpm) at 37 ^°^C.

### 2.3. Fabrication of Chitosan Succinate/Genipin Hydrogel

Chitosan succinate (CS) solution 7 w/v% was prepared by dissolving CS directly in phosphate-buffered saline (PBS, pH 7.4) and stirred for 24 h at 37 ^°^C to complete dissolution. Genipin (GP) was dissolved in sterile distilled water to obtain a 0.1 w/v % stock solution, then different concentrations of genipin (hydrogel A: 0.01%, hydrogel B: 0.03%, and hydrogel C: 0.04% (w/v)) were added dropwise to the CS solution under constant stirring (400 rpm) at room temperature (RT) for 10 min to initiate cross-linking. Subsequently, a total 750 μL of 1:1 phage cocktail of *S. aureus*-targeting phages (APTC-SA13 and APTC-SA4)) [4] was loaded into CS/genipin solution in a total volume of 5 mL with final phage cocktail titre of 7.78×10^8^ PFU/mL. The solution was poured into 24 well plates and left at room temperature overnight to form hydrogel. Gel formation was evaluated using an inversion test, in which the samples were incubated at room temperature for 24 h and then inverted to assess their flow behaviour.

### 2.4. Characterization of CS/genipin Hydrogel

#### 2.4.1. Determination of chemical crosslinking using FTIR

Fourier transform infrared (FTIR) spectroscopy was performed to analyse changes in the molecular structure of the chitosan succinate. First, hydrogels A, B, and C were freeze-dried for 24 hours. Dried samples were placed on the holder, and FTIR spectra were recorded using FTIR spectrometer (Thermo Nicolet NEXUS 870, Waltham, MA, USA) in the range of 4000 to 400 cm^−1^.

#### 2.4.2. Determination of the rheological behaviour of the hydrogel

Dynamic shear rheology was performed to characterise the viscoelastic and flow behaviour of CS hydrogels prepared with varying genipin concentrations (0.01, 0.03, 0.04%w/v). Measurements were conducted using a rotational rheometer (Kinexus Pro+, Malvern Instruments, Worcestershire, UK) equipped with a 20-mm parallel-plate geometry at 25 °C. Hydrogel discs (2 × 2 cm) were fabricated, carefully loaded into the rheometer and allowed to rest for 5 min to reach thermal and mechanical equilibrium. The plate gap was adjusted according to the measured sample thickness using Vernier callipers to ensure full contact between the sample and plate surfaces. The linear viscoelastic region (LVR) for each formulation was determined from preliminary amplitude (strain) sweep tests at a fixed frequency of 1 Hz over a strain range of 0.001–0.1, conducted at oscillation frequencies of 0.1, 1, and 10 Hz. Within the LVR, frequency sweeps (ω = 0.1–100 rad s ¹) were performed to obtain the storage modulus (G′), loss modulus (G″), and damping factor (tan δ = G″/ G′) at 37 °C. Flow behaviour was assessed via steady shear measurements across a shear-rate range of 0–300 s ¹. Shear stress versus shear rate data were fitted to the power law model (τ = K \dotγⁿ), where K (Pa·sⁿ) is the consistency index and n (dimensionless) is the flow behaviour index. Shear thinning was indicated when n < 1. For each formulation, n = 3 independent hydrogel samples were tested, with each measured in triplicate. Results are reported as mean ± SD.

#### 2.4.3. *In Vitro* Swelling Study

The swelling ratio of CS hydrogels containing different genipin concentrations was determined. Hydrogel samples (2×2 cm) were weighed to obtain their initial dry weight (W_0_) and immersed in 5 mL of distilled water at 25 ^°^C. At predetermined time intervals, samples were taken, and extra surface water was removed by using filter paper and immediately weighed (W_t_). The swelling ratio (%) was calculated using the equation:

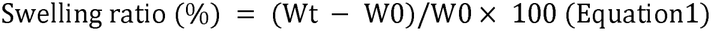

Where W_t_ is the swollen sample weight at time t and W_0_ is the initial dry weight. This experiment was conducted in triplicate.

#### 2.4.4. *In Vitro* Degradation Rate

The *in vitro* degradation rate of the hydrogels (2×2 cm) was evaluated in PBS (5 mL) at 37^°^C to simulate physiological conditions. Each sample was weighed to obtain its initial weight (W_0_) and immersed into the solution. At different time points, samples were removed, dried at 60 for 1 h, and weighed again (W_t_). The percentage weight loss was calculated as follows:

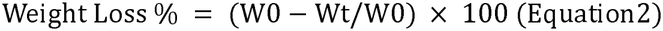

Where W_0_ is the initial weight and W_t_ is the weight after drying at time t.

### 2.5. Biosafety study

#### 2.5.1. MTT assay

The biosafety of the hydrogel was evaluated against HaCaT keratinocytes cell line (Sigma-Aldrich, St. Louis, MO, USA) using MTT (Sigma-Aldrich) assay. In brief, HaCaT cells were cultured in Dulbecco’s Modified Eagle’s Medium (DMEM, high glucose, HEPES, 12,430,054, Thermo Fisher, Scoresby, Australia) supplemented with L-glutamine (2 mM, Thermo Fisher) streptomycin, penicillin (50 U/mL, Thermo Fisher), and Fetal Bovine Serum (10% FBS, qualified, heat inactivated, Thermo Fisher). For the MTT assay, 100 µL of 2 × 10^4^ cells/well were seeded in a 96-well plate and incubated for 24 hours. The cells were then exposed to hydrogel B and C for 1, 2, and 3 days. Hydrogels were removed, and the cells were incubated with 200 µL of MTT reagent (final concentration 0.5 mg/mL) for 4 h at 37 °C. Following incubation, cells were washed with PBS and treated with Dimethyl sulfoxide (DMSO) for 15 min in dark chamber to dissolve formazan crystals. Cells cultured without hydrogel served as the negative control (100% cell viability). The optical density (OD) was measured at 570 nm using a microplate reader (IMark, Bio-Rad). Cell viability was calculated using the formula:

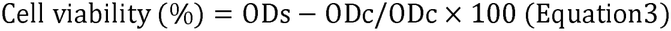

where *ODs* is the optical density of cells treated with hydrogel and *ODc* is the optical density of control cells. All assays were tested in triplicate, and the results were obtained from duplicate independent experiments.

#### 2.5.2. Live/dead cell viability assay

The cell viability was measured using the Live/Dead Backlight ™ viability kit as per the manufacturer’s manual (Thermo Fisher Scientific, Sydney, Australia). HaCaT keratinocytes (Sigma-Aldrich) (5 × 10^6^ cell/well) were seeded in 8 well slide chamber (Thermo Scientific Nunc Lab-Tek with cover) containing fresh media and incubated for 48 h till confluently reached > 80%. Then, cells were exposed to hydrogel B and C for 1, 2, and 3 days, followed by removal of the hydrogel and washing the cells with PBS. Then, cells were stained with a working concentration (1:1) mL of SYTO9 and Propidium Iodide in PBS. The samples were incubated in the dark for 15 min at 25 °C, followed by a PBS wash. Next, 250 µL from formaldehyde 0.1% were added to each well to fix cells and incubated in the dark at 25 °C for 30 min. Then, the solution was removed, and the chamber was then disassembled according to the manufacturer’s instructions, leaving the cells attached to the glass-bottom slide. The slide was put to air-dried completely and subsequently imaged using a confocal laser scanning microscope (LSM700, Zeiss Microscopy, Jena, Germany) 10× magnification, laser gain 620 v and exposure time 2.5 seconds [52].

### 2.6 Determining the antibacterial activity of phage cocktail

The efficiency of the phage cocktail was probed using time kill assay compared to each individual phage to determine the suitability of the cocktail against *S. aureus* at varying multiplicity of infections (MOI) as previously described [5]. In brief, overnight culture of *S. aureus* RN4220 (ATCC, Manassas, VA, USA) was adjusted to OD_600_ 0.2 equivalent to 1.5 × 10^8^ CFU/mL and then diluted 1:100 in TSB broth. Bacteriophages both individually and in 1:1 cocktail were mixed with bacterial suspension at different MOI in the range (0.01, 0.1, and 1) with final volume 200 µL per well. The plate was incubated in CLARIOstar^®^ plate reader (BMG LABTECH, Ortenberg, Germany) at 37 °C, shaking at 180 rpm for 24 hours. The readings were corrected to negative controls (media only). The absorbance (OD_600_) of the culture broth was measured every 60 min after the onset of incubation. The bacteriolytic activity was monitored at each interval time point. The experiment was repeated 3 times in duplicates.

### 2.7 Determination of bacteriophages loading Efficiency

To quantify the loading efficiency (LE%) of phages, the hydrogel loaded with phage cocktail (7.78×10^8^ PFU/mL) was mechanically degraded using Branson Sonifier W-450D (Hielsher, Teltow, Germany) and phage titre was determined before and after sonication in SM buffer containing 0.1% v/v glycerol to investigate the effect of sonication on phage viability. For hydrogel loaded phages, hydrogel discs (2×2 cm) with phage cocktail were placed in a 5 mL SM buffer solution supplemented with 0.1 v/v % glycerol and sonicated at 20 kHz and 7 W for one minute. The vial was placed on ice to prevent heat induced phage inactivation and the probe positioned ∼5 mm above the vial’s bottom. The loading efficiency percentage was calculated as the ratio of phage titre recovered from hydrogel divided by initial phage titre corrected for sonication-induced loss in viability [53].

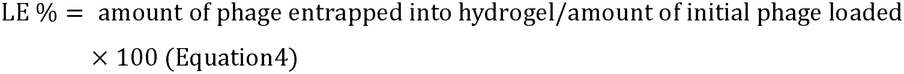

#### 2.7.1. Determination of Phage release kinetics from hydrogel

Phage cocktail (APTC-SA13 and APTC-SA4) release kinetics from hydrogel was determined as previously described with modifications [45]. Hydrogel discs were immersed in 5 mL of SM buffer and incubated at 37 °C with shaking at 120 rpm. At predetermined time points (1 h, 3 h, 5 h, 7 h, 24 h, 48 h, and 72 h), 500 μL of the release medium was withdrawn and replaced with an equal volume of fresh SM buffer to maintain sink conditions. The released phages were quantified using the double layer agar (DLA) plaque assay [5]. The findings were obtained from three independent experiments each measured in triplicates.

### 2.8. Evaluating the antibacterial activity

#### 2.8.1 Evaluating the ability of CS hydrogel to inhibit biofilm formation

The inhibitory effect of the phage cocktail loaded into CS hydrogel cross-linked with genipin on *S. aureus* biofilm formation was assessed using crystal violet assay [13]. Briefly, overnight culture of *S. aureus* was adjusted to 1 McFarland (3 × 10^8^ CFU/mL) and diluted 1:15 in TSB broth. Aliquots of 500 µL of bacterial suspension were placed on the surface of prepared hydrogel samples (phage cocktail loaded and blank CS hydrogel) in 12 well plates (BMG Labtech, Ortenberg, Germany) and incubated statically at 37 ^°^C for 24 h. Biofilms were gently rinsed with 0.9% saline, stained with (0.1 w/v %) crystal violet for 15 min and washed with distilled water to remove excess stain. The biofilms were air-dried, and the stain was dissolved with 30% acetic acid. Absorbance was measured at 595 nm using plate reader. All assays were reported as the average of 3 independent experiments (biological replicates) each composed of two technical replicates.

#### 2.8.2 Antibiofilm activity against established *S. aureus* biofilms

Briefly, overnight culture of *S. aureus* was adjusted to 1.0 ± 0.1 McFarland units, equivalent to approximately 3×10^8^ CFU/mL, diluted 1:15 in Tryptone Soy Broth (TSB) then, 500 µL were added into 24-well microplates (Costar, Corning Incorporated, Corning, USA) and incubated at 37 ^°^C for 2 days. After incubation, wells were washed three times with PBS to remove non-adherent cells. Then, biofilms were exposed to either hydrogel B concentration of genipin (0.03 w/v %) loaded with cocktail phage, blank hydrogel B without phages, and Unformulated phage cocktail, and incubated for 24 h at 37 °C. Following incubation, wells were washed twice with sterile saline followed by processing for crystal violet staining as previously described and the percentage of biofilm reduction was calculated in relation to untreated control [5, 14].

For viability assays, biofilms were extracted from the wells by scraping with sterile pipette tips after incubation with different treatments for 24 h, followed by serial dilution in saline and 100 μL plating on TSB agar plates [52]. The number of bacterial colonies grown on each well was counted and reported as CFU/mL. All assays were repeated in triplicate, and the findings were derived from three independent experiments.

### 2.9 Statistical analysis

All data were analysed using GraphPad Prism v10.1.0. Unpaired t-test and wherever suitable One-way analysis of variance (ANOVA), Two-way ANOVA, and Multiple unpaired t tests multiple comparisons test were used to perform statistical analysis between experimental groups. Statistical significance is indicated as: *p < 0.05, **p < 0.01, ***p < 0.001, and ****p < 0.0001.

## 3. Results

### 3.1. Physicochemical characteristics of hydrogel

#### 3.1.1 Effect of genipin concentration on hydrogel formation and integrity

The effect of genipin as a cross-linker on hydrogel structure was probed. Three different concentrations of genipin were tested 0.01%, 0.03%, 0.04 w/v % and the formed hydrogels were named Hydrogel A, B and C respectively. The gelling time for all formulations was 24 h and the formed gels exhibited dark green colour due to genipin **Figure 2A**.

**Figure 2.**
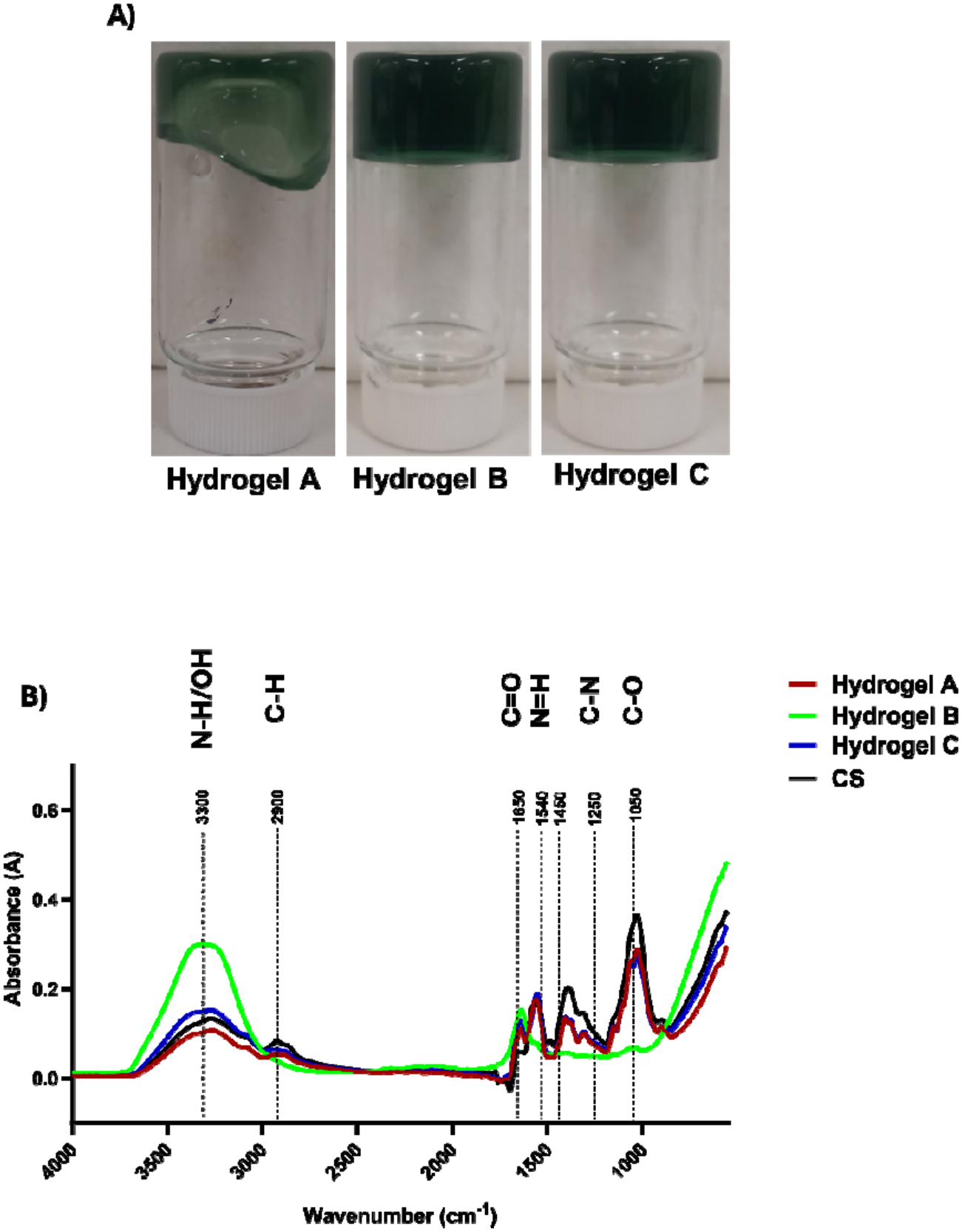
A) Morphology of CS hydrogel at different genipin concentrations after 24 h. Hydrogel A, Hydrogel B, and Hydrogel C correspond to (0.01%, 0.03%, 0.04% w/v), respectively. B) FTIR spectra of CS hydrogels measured by Absorbance (A) at various wavenumbers (cm^−1^) displaying broad O-H and N-H bands (3300 cm-1) indicative of hydrogen bonding, amide I (1650 cm-1), amide II (1540 cm-1) region indicating amide linkage formation.

To confirm the formation of covalent amide bond between genipin and chitosan succinate FTIR spectroscopy was used. As shown in **Figure 2B**, all samples exhibited a broad absorption band in the 3300-3200 cm^−1^ region related to overlapping stretching vibrations of O-H and N-H groups. Hydrogel B exhibited higher absorbance in this region and had stronger hydrogen bond interaction compared to the other hydrogels A and C. Furthermore, Hydrogel B displayed stronger bands at 1650 cm-1 indicative of amide linkage band. In contrast, hydrogels A & C peaks were less intense at 3300 and 1650 cm^−1^compared to B. The lower NH/OH interactions in hydrogel C could be ascribed to the density of cross-linker which likely led to restriction in the mobility of the functional groups, while the weak bond displayed by hydrogel A (0.01% genipin) suggests poor interaction between the aldehyde groups of genipin and the amine groups due to insufficient genipin concentration. The result suggested that 0.03 w/v % genipin concentrations provided an optimal balance between available reactive sites and effective network formation.

#### 3.1.2. Mechanical stability and viscoelastic properties of CS/genipin hydrogel

The effect of three concentrations of genipin on the mechanical stability and viscoelastic behaviour of CS hydrogels was assessed. In amplitude sweep tests (**Figure 3A**), both formulations hydrogel B and C displayed a broad linear viscoelastic region (LVR) (0–6% strain) at 25 °C, where the elastic modulus (G′) was considerably greater than the viscous modulus (G″), with minimal strain dependence. This indicated the formation of solid like networks (tan δ < 1) in both hydrogels. Moreover, hydrogel C exhibited consistently higher G′ values compared to hydrogel B. Frequency sweep measurements (0.1–100 Hz) (**Figure 3B**) confirmed that G′ exceeded G″ over most of the spectrum, indicating dominant elastic behaviour, typical of gel network. G′ was relatively frequency independent, remained mostly constant at low to mid frequencies that shows stable cross-linked structure of storing energy. At the higher frequency, while G″ rose more sharply with frequency and approached G′ at the highest frequencies, G′ increased slightly, representing some stiffening of the network under rapid deformation. The hydrogel B demonstrated higher G′ values and weaker frequency dependence, reflecting enhanced stability of the cross-linked network under dynamic conditions. In contrast, the characteristic feature of a gel was not observed in the hydrogel A with lower concentration of genipin. The amplitude sweeps test displayed G′ and G″ as very low and almost overlapping across the strain range, revealing it had more viscous behaviour. This was further confirmed by frequency sweep data that showed minor differentiation between G′ and G″, consistent with a lack of solid network formation. As a result, hydrogel A could not form stable elastic gel network under these conditions.

**Figure 3.**
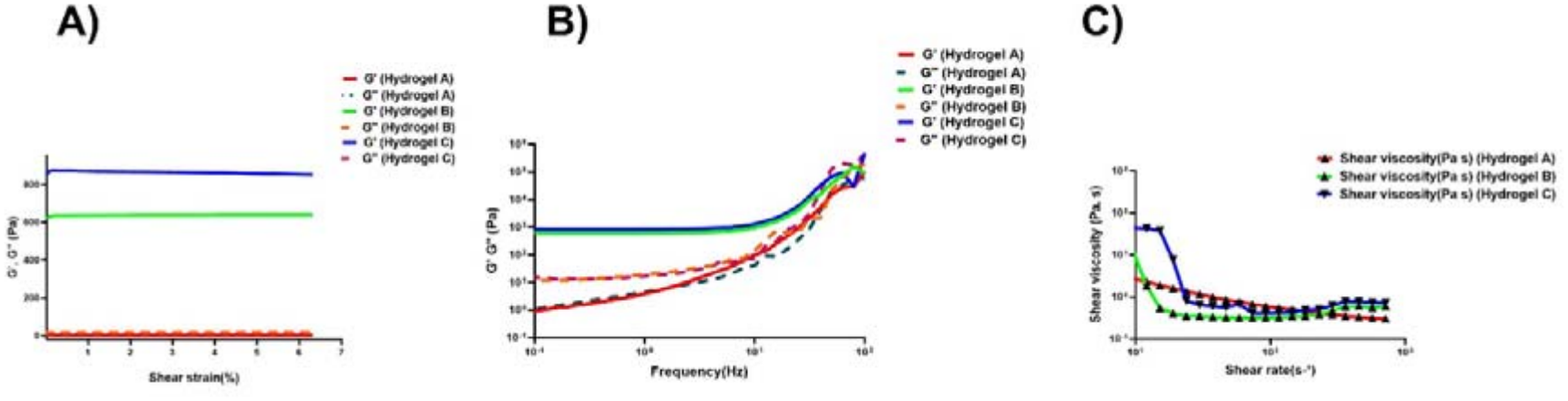
A) the storage modulus (G’) and loss modulus (G”) presented as functions of shear strain (%) for three hydrogels (A, B, and C) in X-axis, and the Y-axis represents modulus in Pascals (Pa). B) Frequency sweep ranging from 0.1 to 100 Hz (X-axis) for the same hydrogels depicted in panel B. The Y-axis shows the modulus in Pascals (Pa). C) shear viscosity profiles of hydrogels A, B, C measured by increasing shear rates ranging from 10 to 1000 that showed in X-axis and Y-axis displays shear viscosity (Pa.s).

All hydrogels displayed shear thinning behaviour in steady shear flow curves (10–300 s ¹; **Figure3C**). As shear rate increased from low to intermediate values, viscosity decreased by approximately one to two orders of magnitude before reaching a near constant plateau at high shear rates. The hydrogel B exhibited higher low shear viscosity and greater initial resistance to flow, whereas the hydrogel C was mechanically stiffer. Overall, these findings indicate that cross linked hydrogels (B and C) possessed adequate elasticity, structural retention at small deformations, and suitable spreading behaviour under applied shear while hydrogel (A) did not yield a gel network. Based on these data, hydrogel B and C were selected for further studies.

### 3.2. Swelling ratio

Based on rheology data, we continued the characterisation with the two formulations B&C only. The swelling behaviour of the hydrogels B and C in water at 25 °C is presented in **Figure 4A**. hydrogel B exhibited a rapid increase in water uptake during the first 8 hours, reaching swelling ratio of approximately 60%, with no further increase recorded after this point for 24 hrs. In contrast, hydrogel C gradually increased in water absorption 40% after 3 hrs followed by gradual increase up to 50% at 24 hrs. The result indicated that increasing genipin concentration to (0.04 w/v %) led to more cross-linking density that restricted water uptake.

**Figure 4.**
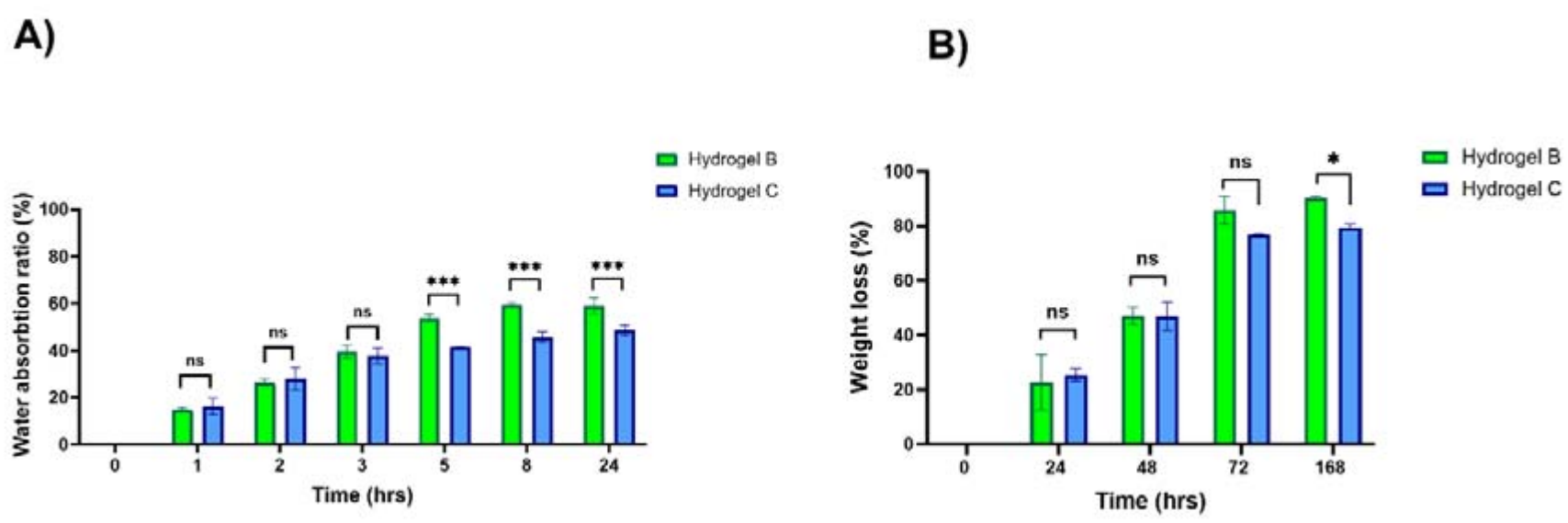
**A)** Swelling ratio (%) presented the percentage of Water absorption ratio of hydrogels B (green) and C (blue) over time (up to 24 hrs). **B)** Weight loss in percent (%) of the weight of the hydrogels B (green) and C (blue) at 24, 48, 72 and 168 hrs. Data presented as mean ± SD (n = 3). Statistical significance was performed using Two-way ANOVA followed by Sidak’s multiple comparisons test, ***p < 0.001; *p < 0.05; ns, p > 0.05.

### 3.3. Degradation ratio

Degradation rate of the hydrogels was measured over 7 days of incubation in PBS, with results shown in **Figure 4B**. Both hydrogels exhibited good stability during the first 24 hours, losing only 20% of their weight followed by 40% after 48 h and 85%-75%, respectively for hydrogel B and C at 72 hrs with no significant differences between the two formulations (p > 0.05). After 168 hrs, a significant difference was observed (p < 0.05), with hydrogel B revealing almost 90% degradation compared with 80% for hydrogel C, indicating greater long-term degradation of hydrogel B.

### 3.4. The CS-genipin hydrogel showed high biocompatibility with human cell lines

The cell viability of HaCaT cells treated with hydrogel B and C after 1, 2 and 3 days is shown in **Figure 5A**. According to MTT viability assay, there was no significant reduction in the viability of cells incubated with either sample after 24 hours of incubation compared to untreated control (cells without hydrogel). After 48 hours, the cell viability was reduced by 19% for hydrogel C compared with untreated control (p < 0.02), whereas no difference was observed between hydrogel B and untreated control (p > 0.05). By 72 hours, both hydrogels reduced the viability of cells hydrogel C to 34% (p < 0.0001) and hydrogel B to >70% (p < 0.0001) compared to control. To confirm the MTT data, the cell viability was further assessed by using Live/Dead staining and confocal microscopy. Representative confocal microscopy images are shown in **Figure 5B**. At 24 h, hydrogel B showed a predominantly green fluorescence pattern, like the control group, revealing a high proportion of viable cells. In contrast, cells treated with hydrogel C exhibited an increased number of red-stained cells. At 48 and 72 h, the proportion of dead cells further increased in groups treated with hydrogel C while hydrogel B continued to show higher number of viable cells with a morphology like the control. These findings are consistent with MTT results and demonstrated that hydrogel B possess good biocompatibility over time.

**Figure 5.**
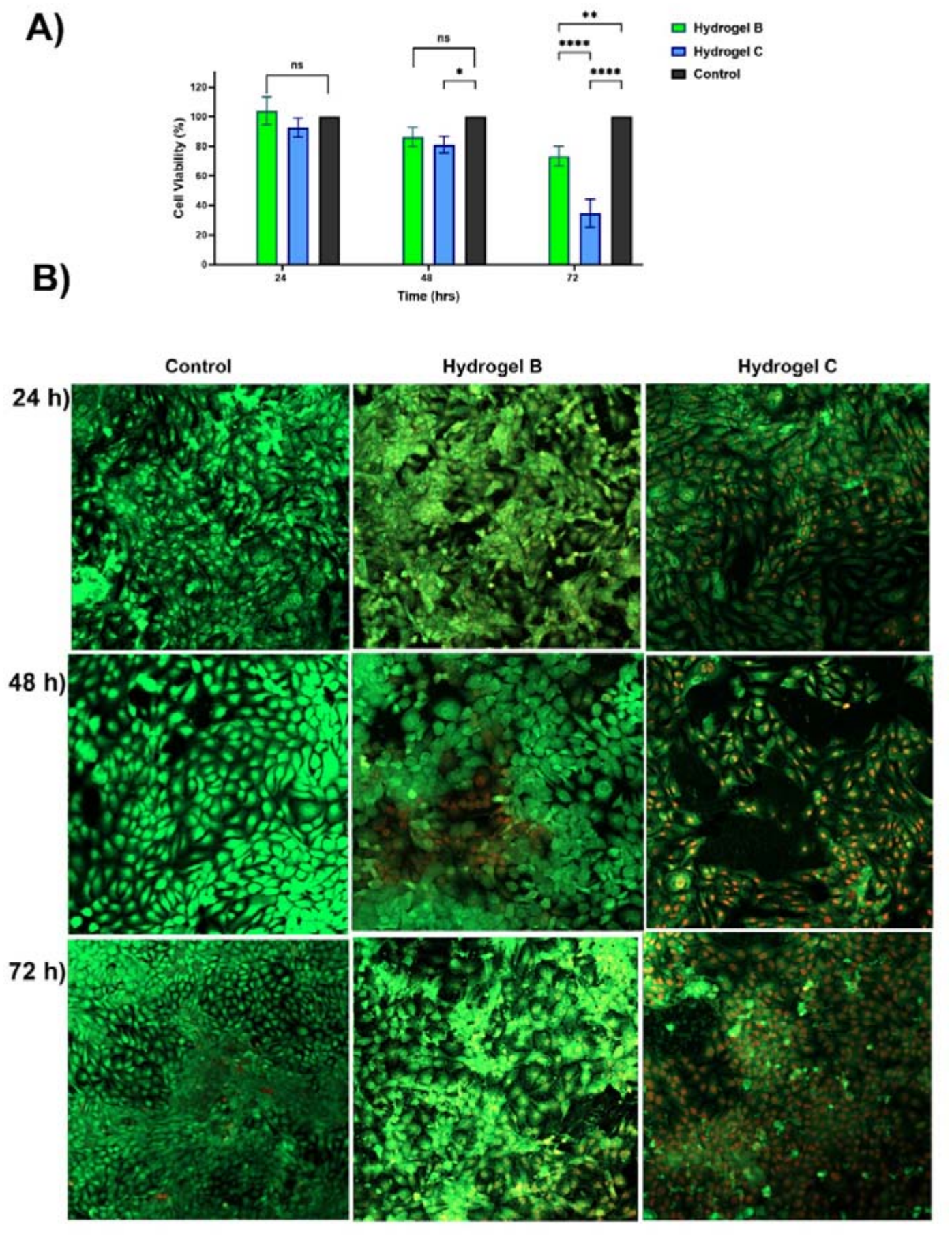
A) The viability of HaCaT cells exposed to hydrogel B (green) and C (blue) after 24, 48, and 72 hrs compared to control (black, normalised). Data is presented as mean ± standard deviation (n=3) and Two-way ANOVA followed by Tukey’s multiple comparisons test. B) Confocal images of HaCaT cells using 10× magnification following treatment with hydrogel B and C compared to control (untreated) after 24, 48, and 72 h and staining with a fluorescence live/dead stain kit, where live cells are stained green and dead cells are stained red.

### 3.5 Hydrogel B exhibited higher phage loading % and sustained release of bacteriophages

We then determined the loading efficiency of the phage cocktail in both hydrogels B and C. The hydrogel was disrupted to enable the release of all the loaded phages. Phage titre in SM buffer solution was determined before and after sonication to determine the phage viability reduction as the result of procedure before conducting loading efficiency experiment. Sonication resulted in a slight but statistically significant reduction less than 0.6 log in infective phage titre (p < 0.01) (Supplementary **Figure S1**). Then, we found that 30% (2.6 × 10^^8^ PFU/gram) of phages were successfully loaded into hydrogel B, whereas only 0.10% (1.82 × 10^^6^ PFU/gram) phages were loaded into hydrogel C. Given the better biosafety and loading efficiency of phages in hydrogel B, we proceeded with the following experiments using hydrogel B only.

The *in vitro* release profile of phages from hydrogel B at 37 °C was conducted. An initial burst release was observed in the first 5 hours where approximately 64% of the loaded phages were released, followed by a slower release pattern with 67% of phage released in 7 hours. After 7 hours the curve plateaued with a sustained release of 68% of the loaded phages after 72 hours **Figure 6A**. The initial burst release of phages could be ascribed to phages adsorbed to the surface of the hydrogel, while the later released phages were likely those entrapped in the hydrogel network. These results indicate the role of cross-linking density in the process of phage diffusion and release kinetics from hydrogel.

**Figure 6.**
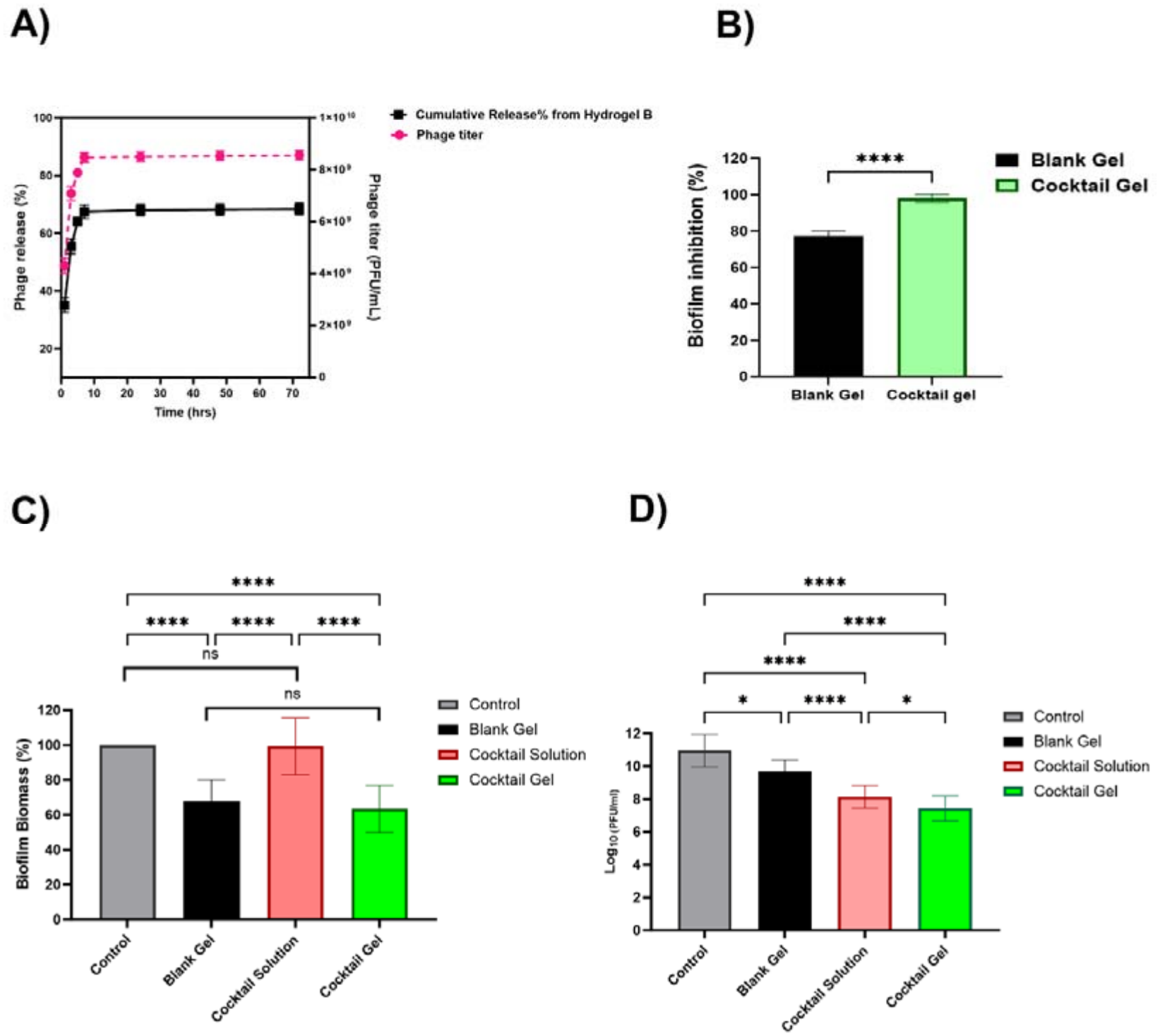
A) Phage release from hydrogel B at 37 °C. Release kinetics of cocktail phage from hydrogel B represented as a percentage of release from the original load (8.5 × 10^9^ PFU/mL) in SM buffer pH (7.4) at 37 °C. Data represent mean ± SD of triplicates. B) Percent biofilm inhibition relative to S. aureus-C284 positive control after incubation with blank hydrogel compared to phage-loaded hydrogel. (C-D) Biofilm biomass in % of established biofilm control (C) and in CFU counts [Log10 (CFU/mL)] (D) after treatment with phage cocktail APTC-SA13/4, phage cocktail loaded into hydrogel B or hydrogel B for 24 hrs. Statistically significance is revealed as * p < 0.05, ** p < 0.01, **** p < 0.0001, one-way ANOVA test followed by Tukey’s multiple comparisons test.

### 3.6. *S. aureus* phage cocktail showed strong antibacterial activity

To determine the compatibility of the phages to be administered as a cocktail, we determined the ability of each phage to inhibit *S. aureus* growth using a time-kill assay. Phage cocktail was compared to individual phages at MOIs of (0.01, 0.1, and 1). Both APTC-SA4 & APTC-SA13 inhibited bacterial growth over 24 hours at all tested MOIs. Although there was some bacterial growth around 6 h, the phages suppressed bacterial growth within 2 hours. The cocktail of APTC-SA4 & APTC-SA13 showed superior antibacterial activity, efficiently suppressing bacterial growth over 24 hours at all tested MOIs without any antagonistic effects (Supplementary **Figure S2**).

### 3.7. Hydrogel B significantly inhibited *S. aureus* biofilm formation and promoted phage antibacterial activity in established biofilms

The antibiofilm efficacy of the phage cocktail (APTC-SA13 and APTC-SA4) in hydrogel B was compared to blank hydrogels and no-treatment control. Initially, we tested the ability of the hydrogel to inhibit the formation of biofilm. Phage-loaded hydrogel B inhibited biofilm formation by 97% ± 2.28% (p < 0.0001) whereas the blank gel inhibited biofilm formation by 77±2.74% (p < 0.0001) compared to control (**Figure 6B**).

Thereafter, we tested the antibiofilm activity against established biofilms. Whilst the cocktail could not significantly reduce the biofilm biomass compared to control, both the blank gel and phage-loaded gel could reduce the biomass by ∼ 70± 12.86% Figure **6C**.

We then determined the number of viable bacteria within the biofilm by colony forming unit counting after biofilm disruption (**Figure 6D**). The viability of the biofilms was significantly reduced by all treatments, where phage-loaded hydrogel reduced the viability by 4 log_10_ compared to 3 log_10_ by unformulated phage cocktail, while the blank gel reduced the viability by only 1.4 log_10_ compared to control (p < 0.0001).

## 4. Discussion

In this study, we optimised a chitosan succinate-based hydrogel crosslinked with genipin as a delivery system for bacteriophages to control infected chronic wounds. Our results demonstrated that hydrogel B, containing 0.03 w/v % genipin was the optimal formulation, as it provided excellent stability and biocompatibility, effectively preserved phages viability, and enabled controlled release that significantly reduced biofilm biomass and viable bacteria.

Chitosan with various molecular weights is widely used for hydrogel fabrication due to its biodegradability, biocompatibility, antibacterial properties, and ability to form hydrogels through physical or chemical cross-linking [34, 35]. Although chemical cross-linkers like glutaraldehyde or formaldehyde can provide superior hydrogel stability, they may involve toxic residuals and harsh reaction conditions, which can reduce phage viability and limit their biomedical applications [26, 34–36]. This has been shown by Liu et al., in which the viability of phage was significantly reduced due to unreacted aldehyde groups from glutaraldehyde [37]. Therefore, in this study, we utilised chitosan succinate (CS), a modified water-soluble chitosan at neutral pH, and genipin (GP), a natural cross-linker, to obtain a hydrogel with good mechanical stability and biocompatibility with phages. FTIR data confirmed the presence of characteristic CS and genipin peaks. While all peaks are aligned with those reported in other studies [38–40], our study showed an extra peak at 1650 cm^−1^ corresponding to (C=O) stretching of carboxylic group, confirming successful succinylation.

The rheological properties of hydrogel B indicated good mechanical elasticity suitable for wound dressing applications. It has been reported that the concentration of genipin affects the elasticity of the hydrogel network [41]. In line with this, our study showed that by increasing the concentration of genipin from 0.01% to 0.03 w/v %, the mechanical strength and viscoelastic behaviour of the hydrogel improved. However, further increasing genipin to 0.04 w/v % (hydrogel C) resulted in a highly rigid structure. Moreover, hydrogel C showed reduced swelling, likely due to the increased density of crosslinking whereas hydrogel B (0.03 w/v %) genipin exhibited better wettability, which suggests that hydrogel B has better potential to absorb wound exudate without excessive gel expansion or loss of network’s integrity. furthermore, the low porosity of C could explain the lower phage loading, where Hydrogel B showed higher phage loading efficiency compared (30%) to hydrogel C (lower than 1%) of the loaded phages likely due to the lower crosslink density of B, which facilitates larger pore size and develop physical entrapment of bacteriophages. Furthermore, the carboxylic groups of genipin can interact with the amino groups of proteins and other biological compounds [42, 43] which could affect phage viability.

Furthermore, Hydrogel B revealed superior biocompatibility with HaCat cells, supporting prolonged cell interaction. Thus, 0.03 w/v % genipin in hydrogel B appears to provide an optimal balance between biocompatibility and mechanical properties to be used as a wound delivery system.

The release behaviour of the phage cocktail from the hydrogel was characterised by a burst release of 64% of the loaded phages followed by sustained release of the remainder of the loaded phages over 72 h following Higuchi release model[44] . Our release data correlate with Dehari et al. in which their microgel system exhibited an initial burst release of bacteriophage loaded gel reaching 50%, followed by a sustained release exceeding 89% during 12 h [45].

This release pattern is beneficial in the context of wound infection, where high phage titre is initially needed to suppress the infection followed by sustained phage release to support prolonged antibacterial effect and prevent infection relapse.

One of the limitations of phage therapy is the lower activity of bacteriophages against established biofilms [46]. While some phages can disrupt biofilm matrix using specific enzymes e.g. depolymerases [47], other phages cannot disrupt biofilms and thus have limited activity against bacteria located deeply within biofilms [48]. Although the current phage cocktail controlled bacterial growth over 24 hours in its planktonic form, they could not significantly reduce the biofilm matrix due to the absence of depolymerase enzymes [14]. However, within the hydrogel their antibacterial activity was significantly improved. This is ascribed to the likely disruption of the biofilm matrix by the hydrogel and the exposure of *S. aureus* to the phage cocktail.

These results agree with recent studies reporting that phage loaded hydrogels can effectively decrease biofilm biomass [24, 49]. Furthermore, the polycationic interaction of CS with the negative charge of extracellular polymeric substances (EPS) had lower direct bactericidal activity [50]. In our study, blank hydrogel significantly disrupted biofilm biomass while it did not achieve an equivalent reduction in CFU, indicating that hydrogel can contribute to matrix reduction whereas the phages were the effective bactericidal agents in the formulation. The inherent antibacterial activity of chitosan-based delivery system is well documented in the literature [51]. For instance, Del Pozo et al. developed chitosan-streptomycin conjugates incorporated into lysozyme-responsive hydrogels. It was observed that biofilm reduction is not only due to antibacterial activity of the loaded antimicrobials, but also to electrostatic interactions between the positively charged chitosan and negatively charged biofilm matrix which cause biofilm destabilization and improved antibiotics access [51].

Although this study has some limitations as the antibacterial activity was only tested in *vitro* against *S. aureus,* it highlights the importance of combining phage therapy with smart delivery systems to translate the potential of phage therapy into a widely applied treatment model for infected chronic wounds. Future studies are planned to test the suitability of this as a delivery system against other bacterial biofilms commonly found in chronic wounds such as *P. aeruginosa*. Further, more sophisticated models such as *ex vivo* and *in vivo* models are required before proposing the use of the current hydrogel as an effective phage delivery system to control infected chronic wounds.

## 5. Conclusion

Herein, we successfully developed a biocompatible CS/GP hydrogel as a bacteriophage delivery system against *S. aureus* chronic infection. The optimized formulation containing 0.03 w/v genipin as crosslinker showed good elasticity to enable its use as a wound dressing. Most importantly, the developed hydrogel showed high biocompatibility, sustained release of phages overtime, and enhanced antibiofilm activity, achieving ∼70% reduction in biofilm biomass compared to unformulated phages, along with significant reduction (4 log_10_) in the biofilm viability, enabling successful reduction of *S. aureus* biofilms. Future *in vivo* evaluation studies are warranted to determine the long-term antibacterial activity of the phage-loaded hydrogels and the potential of this system to reduce bacterial burden and promote wound healing.

## Corresponding Author

**Muhammed Awad-**Department of Surgery-Otolaryngology Head and Neck Surgery, Basil Hetzel Institute for Translational Health Research, Central Adelaide Local Health Network, Adelaide 5011, Australia. The Department of Surgery, Faculty of Health and Medical Sciences, Adelaide University, Adelaide 5000, Australia. https://orcid.org/0000-0002-0402-6406.

## Authors Information

**Zahra Aliakbar Ahovan**-Department of Surgery-Otolaryngology Head and Neck Surgery, Basil Hetzel Institute for Translational Health Research, Central Adelaide Local Health Network, Adelaide 5011, Australia. The Department of Surgery, Faculty of Health and Medical Sciences, Adelaide University, Adelaide 5000, Australia. https://orcid.org/0009-0000-1218-3711.

**Emma Barry**-Department of Surgery-Otolaryngology Head and Neck Surgery, Basil Hetzel Institute for Translational Health Research, Central Adelaide Local Health Network, Adelaide 5011, Australia. The Department of Surgery, Faculty of Health and Medical Sciences, Adelaide University, Adelaide 5000, Australia. https://orcid.org/0000-0003-2742-5650;

**Alkis J. Psaltis**-Department of Surgery-Otolaryngology Head and Neck Surgery, Basil Hetzel Institute for Translational Health Research, Central Adelaide Local Health Network, Adelaide 5011, Australia. The Department of Surgery, Faculty of Health and Medical Sciences, Adelaide University, Adelaide 5000, Australia. https://orcid.org/0000-0003-2967-1855.

**Peter-John Wormald-**Department of Surgery-Otolaryngology Head and Neck Surgery, Basil Hetzel Institute for Translational Health Research, Central Adelaide Local Health Network, Adelaide 5011, Australia. The Department of Surgery, Faculty of Health and Medical Sciences, Adelaide University, Adelaide 5000, Australia. https://orcid.org/0000-0001-7753-7277.

**Sarah Vreugde-**Department of Surgery-Otolaryngology Head and Neck Surgery, Basil Hetzel Institute for Translational Health Research, Central Adelaide Local Health Network, Adelaide 5011, Australia. The Department of Surgery, Faculty of Health and Medical Sciences, Adelaide University, Adelaide 5000, Australia. https://orcid.org/0000-0003-4719-9785;

## Author Contributions

Z.A.A. conceptualization, formal analysis, methodology, validation, and writing original draft. E.B. writing-review & editing, A.J.P. writing-review & editing, P.J.W. supervision, writing-review & editing, S.V. supervision, conceptualization, validation, visualization, and writing-review & editing, M.A. supervision, conceptualization, validation, visualization, and writing-review & editing

## Data availability statement

The data that support the findings of this study are available from the corresponding author upon reasonable request.

## Acknowledgements

ZA is grateful for the scholarship and funding from Adelaide University

## Supporting Information Statement

Supporting information is available from the Wiley Online Library.

## Table of Content

A biocompatible chitosan succinate/genipin hydrogel provides localized and sustained release of bacteriophages targeting Staphylococcus aureus biofilms. The developed hydrogel keeps phage activity and enables sustain release for 72 h. hydrogel loaded phage shows enhanced antibiofilm activity compared with unformulated phage solution, highlighting the potential of this applicant for reducing biofilm associated chronic wound infections.

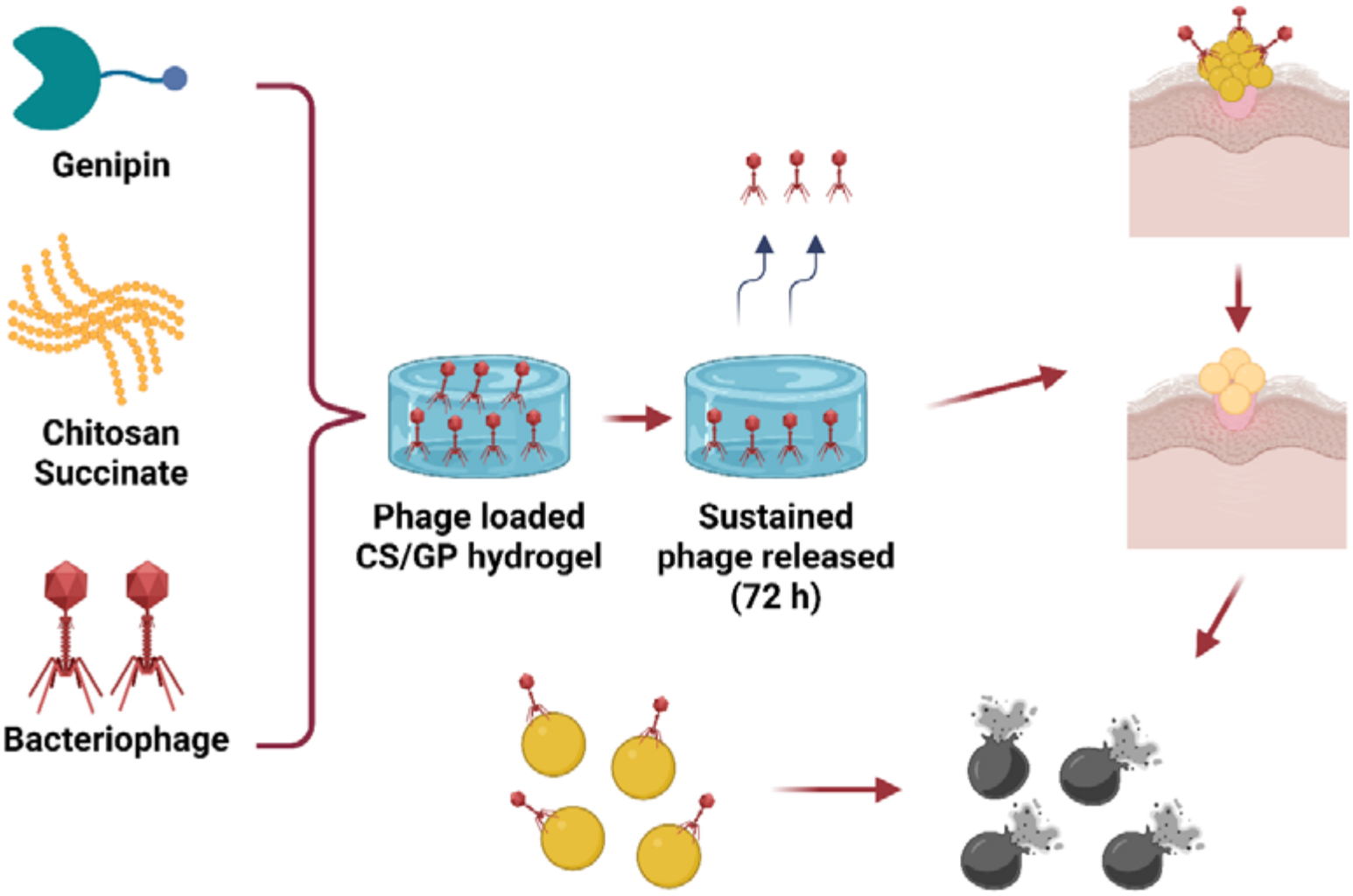

