## Supplementary material for "A novel chitosan hydrogel as Bacteriophage Carriers: Optimization, Characterization, and Antibiofilm Efficacy": Figure S1

Zahra Aliakbar Ahovan ^a,b^, Emma Barry ^a,b^ , [Alkis J. Psaltis](https://www.sciencedirect.com/author/16686625100/alkis-james-psaltis) ^a,b^ , Peter-John Wormald ^a,b^, Sarah Vreugde^*^ ^a,b^ Muhammed Awad^*^ ^a,b^

a. Department of Surgery-Otolaryngology Head and Neck Surgery, Basil Hetzel Institute for Translational Health Research, Central Adelaide Local Health Network, Adelaide 5011, Australia.

b. The Department of Surgery, Faculty of Health and Medical Sciences, Adelaide University, Adelaide 5000, Australia

**Supplementary Figures**

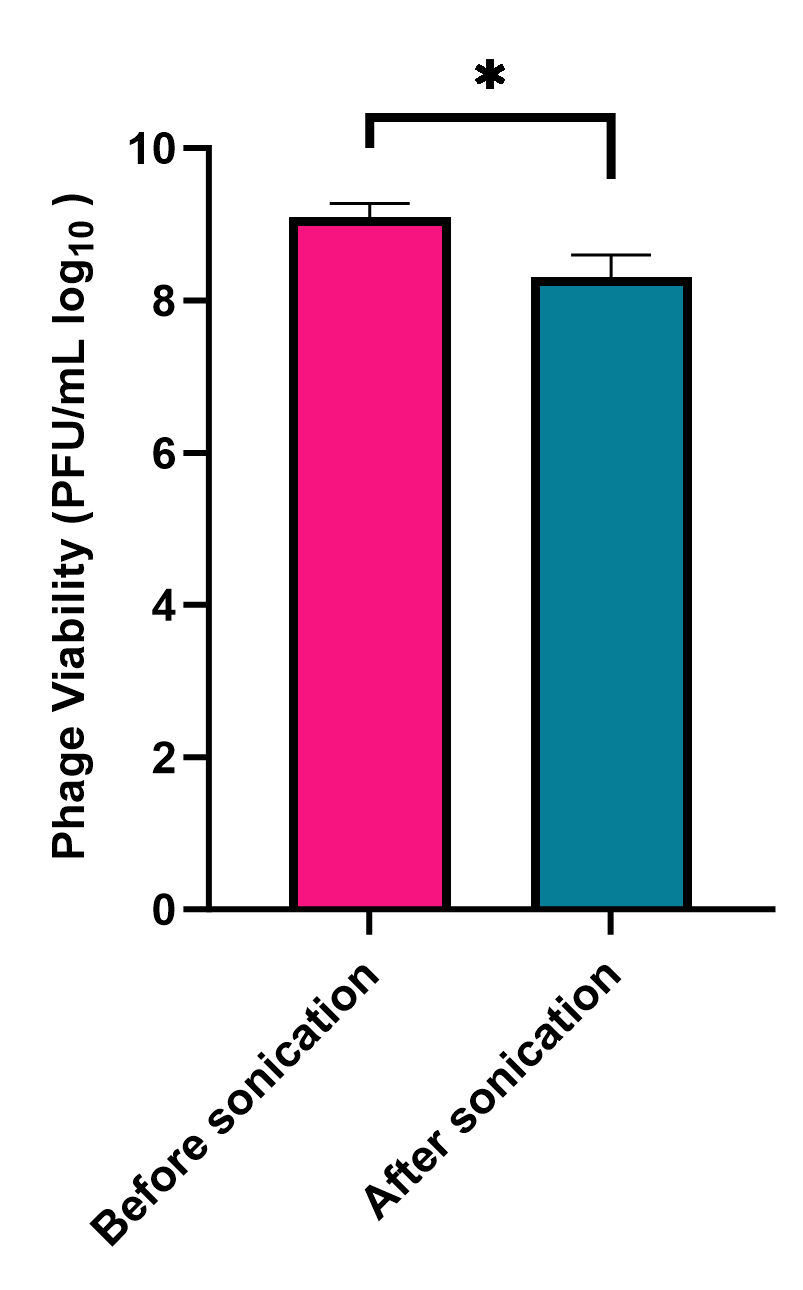

**Figure S1.** Phage viability before and after sonication in SM buffer supplemented with 0.1% (v/v) glycerol, resulted in less than 0.6 log reduction in the viability of phage which a slight but significant reduction was observed after sonication (p < 0.01). Data are presented as mean ± SD. Statistical analysis was performed using unpaired t- test.

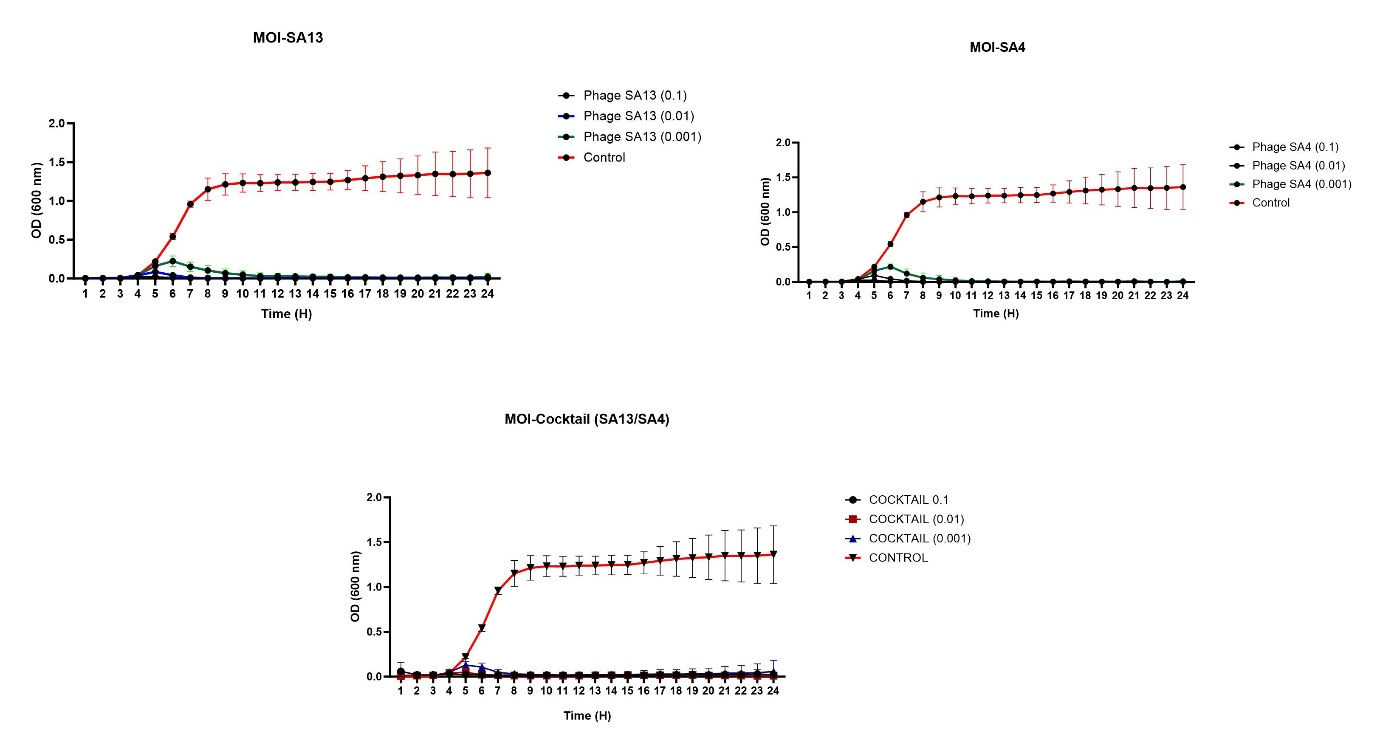

**Figure S2.** Time-kill kinetics of *S. aureus* bacteriophages. Growth pattern of *S. aureus*-RN4220 incubated with individual phages APTC-SA13, APTC-SA4, and cocktail phages APTC-SA13/4 (MOI) in range between (0.001-0.1).
